# A quantitative MDSC infiltration assay in a colorectal cancer organoid-stromal microenvironment for immuno-oncology candidate evaluation

**DOI:** 10.64898/2026.12.16.774721

**Authors:** Yoon-Ha Go, Dong Oh Kim, Phuong Lan Nguyen, Hyeoun ji Kim, Eun Jung Kim, Yoori Shin, Dong Uk Lim, Dong-Youn Hwang, Jongman Yoo, Wookyeom Yang

## Abstract

Myeloid-derived suppressor cells (MDSCs) are central drivers of immunosuppression and immunotherapy resistance in cancer, yet human-cell-based assays that quantify MDSC function and trafficking within the tumor microenvironment remain limited. Here we developed an integrated in vitro workflow to generate, characterize, and pharmacologically probe MDSC-like cells in a colorectal cancer (CRC) organoid–stromal microenvironment. THP-1 cells differentiated with G-CSF and IL-4 acquired a myeloid/MDSC-like phenotype, with a rising CD33^+^CD11b^+^ fraction that was predominantly CD15^+^, together with a pro-angiogenic, extracellular-matrix (ECM)-remodeling secretome enriched for myeloid-recruiting and immunoregulatory factors, and were phenotypically separable from M0/M1 macrophages. These cells suppressed T-cell clustering and lymphocyte recovery in direct co-culture in a cell-dose–dependent manner, and also on exposure to conditioned medium alone, indicating that secreted factors contribute to suppression. To quantify trafficking, we established a Matrigel-coated transwell assay in which MDSC-like cells migrated toward CRC organoids and/or cancer-associated fibroblasts (CAFs); organoids and CAFs, individually and in combination, increased infiltration of CD33^+^CD11b^+^ MDSC-like cells relative to medium alone, without evidence of a further increase when both cues were present together. Screening MDSC-targeting agents by three-dimensional cytotoxicity and infiltration assays, the COX-2 inhibitor tolfenamic acid significantly reduced infiltration at every concentration tested across four orders of magnitude, at concentrations that were not cytotoxic to any cell type in the model, with a reduction of the same direction, reaching significance by direct enumeration in lung cancer organoids; the STAT3 inhibitor C188-9 was selectively cytotoxic to MDSC-like cells but also disrupted organoid architecture, so its apparent effect on infiltration cannot be attributed to trafficking alone. This organoid–CAF platform provides a human-cell-based framework for measuring MDSC infiltration and an early read on candidate selectivity and anti-trafficking activity.

## 1 Introduction

Myeloid-derived suppressor cells (MDSCs) are a heterogeneous population of immature myeloid cells that expand during cancer and chronic inflammation and acquire potent immunosuppressive activity (1–4). In humans, MDSCs are commonly described as CD11b^+^CD33^+^ cells with low or absent HLA-DR expression, comprising monocytic (M-MDSC) and granulocytic/polymorphonuclear (PMN-MDSC) subsets (5, 6). They suppress anti-tumor immunity through arginine depletion (*ARG1*), nitric oxide and reactive oxygen species, and immunoregulatory cytokine signaling, which collectively blunt T-cell and NK-cell activity and promote immune tolerance (7, 8).

Because these mechanisms directly weaken cytotoxic immune responses, increased MDSC burden is frequently associated with tumor progression and unfavorable outcomes across cancer types (9, 10). In immuno-oncology, MDSCs are recognized as a major barrier to immune checkpoint blockade (ICB) because they establish an immunosuppressive tumor microenvironment and can support primary resistance or post-therapy relapse (11, 12). Accordingly, MDSC abundance and functional state have been proposed as biomarkers of immunotherapy response, and multiple MDSC-directed strategies are in development, including depletion (e.g., CSF-1R–axis approaches), blockade of trafficking (e.g., CXCR1/2 or CCR pathways), and functional reprogramming or inhibition (e.g., arginase- or COX-2–related pathways) (11, 13–15).

Despite this rationale, clinical translation of MDSC-targeting agents remains challenging, in part because robust functional assays that quantify MDSC activity and migration in a human setting are still lacking. Efficacy testing has relied heavily on animal models, which capture systemic immunity and whole-body pharmacology but suffer from species differences in myeloid biology and limited predictivity for human responses. What is needed alongside them is a human-cell system in which the tumor compartment retains patient-derived architecture and the myeloid compartment can be manipulated and measured directly. Patient-derived tumor organoids satisfy the first requirement, because they preserve key tumor-intrinsic features and are amenable to scalable drug testing (16, 17), and organoid–immune co-culture systems now allow immune–tumor interactions to be interrogated directly (18, 19). What organoid monocultures do not provide is the stromal and trafficking context in which MDSCs operate, since they lack vasculature, circulating immune dynamics, and fibroblasts unless these are purposefully engineered or co-cultured (18, 20). Adding a defined stromal compartment together with a physical barrier that myeloid cells must cross is therefore the step that turns an organoid culture into a system in which MDSC recruitment can be measured.

Colorectal cancer (CRC) is a clinically relevant setting for this problem. Circulating and tumor-infiltrating MDSCs are increased in patients with CRC and correlate with stage and metastasis, and MDSC-mediated immunosuppression is regarded as a barrier to immunotherapy in this disease (21, 22). In this study we established an in vitro assay system to evaluate MDSC-related functions in a CRC organoid–stromal microenvironment. THP-1–derived MDSC-like cells were characterized by their myeloid phenotype, immunoregulatory gene expression, secreted protein profile, and suppressive effects on resting and activated immune cells. We further developed a Matrigel-coated transwell assay to quantify the infiltration of MDSC-like cells toward CRC organoids, CAFs, or their combination. Finally, candidate MDSC-targeting agents were evaluated based on their effects on cell viability and on MDSC infiltration. This study provides an organoid-based experimental method for the quantitative assessment of MDSC infiltration and for the evaluation of MDSC-modulating compounds.

## 2 Materials and Methods

### 2.1 Ethics statement

Human tumor tissues and peripheral blood were obtained with written informed consent from all participants. Colorectal cancer tissue was collected under approval of the Institutional Review Board (IRB) of CHA Bundang Medical Center, CHA University (IRB no. 2020-04-019); pancreatic cancer tissue under approval of the IRB of Gangnam Severance Hospital, Yonsei University Health System (IRB no. 3-2017-0369); and lung cancer tissue (lines LC#1 and LC#2) under approval of the IRB of Seoul National University Bundang Hospital (IRB no. B-2305-828-302). Peripheral blood used for the isolation of peripheral blood mononuclear cells (PBMCs) was obtained from a lung cancer patient at Seoul National University Bundang Hospital and was provided together with the lung cancer tissue under the same IRB approval (IRB no. B-2305-828-302). All procedures were performed in accordance with the Declaration of Helsinki and relevant institutional guidelines.

### 2.2 Cell lines and patient-derived organoids

#### THP-1

The human monocytic cell line THP-1 (23) was obtained from the American Type Culture Collection (ATCC, cat. no. TIB-202) and cultured in RPMI 1640 supplemented with 10% fetal bovine serum (FBS) and 1% penicillin–streptomycin at 37°C in 5% CO₂, and passaged to maintain appropriate density prior to use.

#### CCD-18Co (CAF model)

CCD-18Co is a non-malignant, non-tumor-derived human colonic fibroblast line, used here as a stromal/CAF-surrogate rather than as a tumor-activated CAF line with confirmed activation markers (e.g., α-SMA, FAP); throughout this manuscript “CAF” refers to this surrogate model unless otherwise stated. CCD-18Co was obtained from the Korean Cell Line Bank (KCLB, cat. no. 21459) and cultured in high-glucose DMEM with 10% FBS and 1% penicillin–streptomycin at 37°C in 5% CO₂, with medium changed every 2–3 days and passaging at appropriate confluence.

#### Colorectal cancer (CRC) organoids

Patient-derived CRC organoids were established from fresh primary surgical tumor tissue of one patient. Specimens were transported in Advanced DMEM/F12 with penicillin–streptomycin, gentamicin, and antibiotic–antimycotic, washed in DPBS containing the same antibiotics, and dissociated in Advanced DMEM/F12 with collagenase II at 1.5 mg/mL, hyaluronidase at 20 µg/mL, DNase I, Y-27632, and antibiotics. Dissociated cells were seeded in 48-well plates in organoid growth medium (Advanced DMEM/F12 with HEPES, GlutaMAX, penicillin–streptomycin, WRN and RSPO1 conditioned media, B27 [with vitamin A], N-acetylcysteine, nicotinamide, human EGF, human gastrin-1, A83-01, SB202190, and PGE2). Medium was refreshed every 2–3 days; organoids were passaged with TrypLE every 7–9 days (24).

#### Lung cancer (LC) organoids

Patient-derived LC organoids were established from fresh primary surgical tumor tissue of two independent patients (lines LC#1 and LC#2). Specimens were transported in Advanced DMEM/F12 with penicillin–streptomycin, gentamicin, and antibiotic–antimycotic, washed in DPBS containing the same antibiotics, and dissociated in Advanced DMEM/F12 with collagenase II at 2 mg/mL, antibiotic–antimycotic, DNase I, and Y-27632. Dissociated cells were seeded in 48-well plates in organoid growth medium (Advanced DMEM/F12 with HEPES, GlutaMAX, penicillin–streptomycin, antibiotic–antimycotic, RSPO1 conditioned medium, B27 [with vitamin A], N-acetylcysteine, nicotinamide, FGF10, Noggin, A83-01, FGF7, SB202190, and heparin). Medium was refreshed every 2–3 days; organoids were passaged with TrypLE every 7–14 days (25).

#### Pancreatic cancer (PC) organoids

Patient-derived PC organoids were established from fresh primary surgical tumor tissue of two independent patients (lines PC#1 and PC#2). Specimens were transported in Advanced DMEM/F12 with penicillin–streptomycin, gentamicin, and antibiotic–antimycotic, washed in DPBS containing the same antibiotics, and dissociated in Advanced DMEM/F12 with collagenase II at 2.5 mg/mL, DNase I, and Y-27632. Dissociated cells were seeded in 48-well plates in organoid growth medium (Advanced DMEM/F12 with HEPES, GlutaMAX, penicillin–streptomycin, Wnt and RSPO1 conditioned media, B27 [with vitamin A], N-acetylcysteine, nicotinamide, FGF10, Noggin, human EGF, human gastrin-1, A83-01, and heparin). Medium was refreshed every 2–3 days; organoids were passaged with TrypLE every 7–14 days (26).

Each patient-derived line was established from a different donor, and the clinicopathological characteristics of all organoid lines are summarized in **Supplementary Table S4**. Notably, the two lung cancer lines represent different histological subtypes of non-small-cell lung cancer, LC#1 being a squamous cell carcinoma and LC#2 an acinar-predominant adenocarcinoma, and they also differ in stage, *EGFR* status, and prior treatment. Clinicopathological annotation available for each line was limited to the information released by each source institution under its data-transfer and personal-information protection policy; all specimens were provided in de-identified form, and fields that were not released are shown as not available (NA) in Supplementary Table S4.

#### PBMC

Peripheral blood mononuclear cells (PBMCs) were isolated by Ficoll density-gradient centrifugation at 400 × g for 30 min with acceleration 1 and brake 0, followed by red-blood-cell lysis. PBMCs were washed, counted, and cryopreserved in 90% FBS with 10% DMSO in liquid nitrogen, then thawed as needed.

### 2.3 THP-1 differentiation into MDSC-like cells and macrophages

MDSC-like cells were generated using a previously described G-CSF/IL-4 protocol for the THP-1 myelomonocytic precursor line (27). On day 0, THP-1 cells were seeded in 12-well non-treated plates at 5–6 × 10⁵ cells/well in 1 mL medium and divided into an untreated control and a treatment group supplemented with G-CSF (100 ng/mL) and IL-4 (20 ng/mL). On day 3, viability and counts were assessed, cells were split 1:2, and fresh medium plus cytokines were added. On day 7, cells were re-assessed and harvested as THP-1–derived MDSC-like cells.

As a phenotypic benchmark, THP-1 cells were differentiated in parallel into M0 macrophages with phorbol 12-myristate 13-acetate at 50 nM for 48 h, rested for 24 h in medium without phorbol ester, and polarized to M1 with LPS at 100 ng/mL and IFN-γ at 20 ng/mL for 24 h, following established protocols for phorbol-ester–driven THP-1 macrophage differentiation and polarization (28). Both differentiation arms were analyzed with the same flow-cytometry and qRT–PCR panels.

### 2.4 Flow cytometry

Cells were pelleted at 2,000 rpm for 5 min at room temperature, washed once in FACS buffer, resuspended in 50 µL FACS buffer, and stained with fluorochrome-conjugated antibodies together with matched isotype controls at manufacturer-recommended concentrations for 30– 45 min at 4°C in the dark. After two washes, cells were resuspended in 200 µL FACS buffer and acquired on an Attune NxT flow cytometer (Thermo Fisher Scientific), with 10,000 events collected per sample. FACS buffer consisted of DPBS supplemented with 2% FBS and 0.5 mM EDTA. Myeloid phenotyping used antibodies against CD33, CD11b, CD14, CD15 (SSEA-1), HLA-DR, PD-L1 (CD274), and CD80; lymphocyte phenotyping used antibodies against CD3, CD4, CD8a, CD25, CD69, and CD56 (NCAM). Primary antibodies were sourced from BioLegend (San Diego, CA, USA) and BD Biosciences (Franklin Lakes, NJ, USA); fluorochrome, clone, supplier, and catalog number for each antibody, together with matched isotype controls, are listed in Supplementary Table S2. Gates were set on isotype controls, and quadrant boundaries for the CD14/CD15 analysis were kept constant across all conditions within an experiment. For the transwell infiltration assay (Sections 2.8–2.9), lower-chamber cells were additionally stained with anti-EpCAM and anti-HLA-DR and gated on singlets and EpCAM−HLA-DR− events prior to CD33/CD11b analysis, to exclude organoid-derived epithelial cells (EpCAM⁺) and antigen-presenting or stromal cells (HLA-DR⁺) from the infiltrated-MDSC-like-cell readout (Figures 4C, 5D).

### 2.5 qRT–PCR

Total RNA was extracted with TRIzol. 1 µg RNA was reverse-transcribed (AccuPower RocketScript Cycle RT Premix), and quantitative PCR was performed with SYBR Premix Ex Taq on a Bio-Rad system in technical triplicate with a no-template control. Replicate numbers reported in the figure legends (n) denote independent differentiation experiments; each was measured in technical triplicate. Relative expression was normalized to *GAPDH* using the comparative C_t_ method (2^−ΔΔCt^). All primer pairs were run at an annealing temperature of 58°C. Primer sequences are listed in **Supplementary Table S1**; *NOS2* is listed there under its protein-level synonym iNOS.

### 2.6 Proteome profiler cytokine array

Secreted proteins were profiled in day-7 culture supernatants of control and MDSC-differentiated THP-1 cells with a membrane-based human cytokine array (Proteome Profiler) according to the manufacturer’s instructions. Equal supernatant volumes were incubated on antibody-spotted membranes; captured analytes were detected with a biotinylated detection-antibody cocktail and streptavidin–HRP followed by chemiluminescence. Spot intensities were quantified by densitometry, normalized to on-membrane reference spots, and background-subtracted. Each analyte is spotted in duplicate on the array membrane, and the paired spot intensities were averaged. One membrane was run per condition (untreated control and MDSC-differentiated), so the array is reported as a single, unreplicated descriptive screen; G-CSF and IL-4 were excluded from interpretation as differentiation-medium components.

### 2.7 Immunosuppressive-function assay

Immunosuppression was assessed in two formats: direct co-culture, in which target cells and MDSC-like cells were mixed in the same well, and exposure to conditioned medium harvested from MDSC-like cells, which tests the contribution of secreted factors. For direct co-culture, 1 × 10⁵ target cells were combined with MDSC-like cells at target:MDSC ratios of 1:0.25, 1:0.5, and 1:1 in T-cell medium, consisting of RPMI 1640 with 10% AB serum and IL-2 at 20 ng/mL, supplemented with G-CSF at 100 ng/mL and IL-4 at 20 ng/mL. For the conditioned-medium format, supernatants were collected from MDSC-like cells on day 7 of differentiation, cleared of cells, and mixed with T-cell medium to final concentrations of 0%, 25%, 50%, 75%, and 100%; conditioned medium is abbreviated CM hereafter. As targets we used resting PBMCs for the main analysis and, to test activated effectors, anti-CD3/CD28 Dynabead-activated PBMCs and isolated CD8^+^ T cells. For activation, anti-CD3/CD28 Dynabeads were added at 10% of the total cell number and maintained throughout the culture period; CD8^+^ T cells were isolated by negative selection using the CD8^+^ T Cell Isolation Kit, human, Miltenyi Biotec, cat. no. 130-096-495, RRID:AB_3073903. Assays were maintained for up to 7 days, with bright-field imaging on days 0, 3, and 7. T-cell cluster area on day 7 was quantified in QuPath (29). Cells were harvested at the endpoint and analyzed by flow cytometry for T-cell/NK-associated markers. Because MDSC-like cells and target cells shared the same well in the direct co-culture format, this format does not separate cell-contact–dependent from secreted mechanisms; a transwell-separated co-culture was not performed in this study.

### 2.8 Transwell infiltration assay

The assay design follows the rationale that organoid monocultures lack stromal components and that adding CAFs restores key features of the tumor microenvironment (30, 31). One day before the assay, CCD-18Co CAFs were seeded into the lower chamber at 7 × 10⁴ cells/well in CAF medium. The upper insert, which carried a membrane with 5-µm pores, was coated with 40 µL of diluted Matrigel and incubated at 37°C for 2–3 h. THP-1–derived MDSC-like cells were washed in DPBS and resuspended in infiltration medium, RPMI 1640 with 0.5% FBS, at 2 × 10⁶ cells/mL. Organoids were harvested 3–5 days after passage, dissociated into single cells with TrypLE, and counted; each lower chamber that received organoids was seeded with 5 × 10⁴ organoid-derived single cells, which reaggregated into organoid structures during the assay. Lower chambers received 650 µL of infiltration medium containing organoids and/or CAFs as indicated, and 100 µL of the MDSC-like cell suspension, corresponding to 2 × 10⁵ cells per chamber, was added to the insert. Bright-field images of the lower chamber were taken at 48 h, after which lower-chamber cells were harvested for flow cytometry; organoid-containing groups received an additional TrypLE step to obtain single cells.

### 2.9 Drug profiling

#### Selective cytotoxicity

Dose–response assays were performed on CCD-18Co CAFs, THP-1–derived MDSC-like cells, and CRC organoids in 96-well plates, with CAFs and MDSC-like cells seeded at 5,000 cells/well and organoids at 2,000 cells/well without Matrigel domes. We assembled a panel covering STAT3, IL-10, COX-2, arginase, and c-Kit, targets that recur among candidate strategies for reversing MDSC-mediated immunosuppression (32). The panel comprised C188-9 as a STAT3 inhibitor (33), a BT-063 biosimilar as an anti–IL-10 antibody, tolfenamic acid as a COX-2 inhibitor, Arginase inhibitor 1, and pexidartinib as a c-Kit inhibitor; C188-9, the BT-063 biosimilar, tolfenamic acid, and pexidartinib were purchased from Selleckchem (Houston, TX, USA); Arginase inhibitor 1 was purchased from MedChemExpress (Monmouth Junction, NJ, USA). Catalog numbers and solvent information are listed in Supplementary Table S3. Four-point, 10-fold serial dilutions were applied for 72 h with a vehicle-only control, spanning 0.01–10 µM for the small-molecule compounds and 0.01–10 µg/mL for the anti–IL-10 antibody. Viability was measured by CellTiter-Glo 3D, normalized to vehicle, and IC₅₀ values were obtained by nonlinear regression using a variable-slope log[inhibitor] versus normalized-response model in GraphPad Prism 8.

#### Infiltration inhibition

For compounds with measurable cytotoxicity, infiltration-assay concentrations were set below the IC₅₀ determined above, so that infiltration was assessed at concentrations not overtly cytotoxic to MDSC-like cells. For compounds without measurable cytotoxicity over the tested range, concentrations were selected as follows: for tolfenamic acid, the maximum concentration of 10 µM was set close to a reported COX-2 inhibitory IC₅₀ of 13.49 µM in LPS-stimulated canine DH82 monocyte/macrophage cells (34); we note this reference value comes from a non-human cell system and that reported COX-2 IC₅₀ values for tolfenamic acid vary considerably by assay format (purified-enzyme values as low as 0.2 µM have also been reported), so this concentration should be regarded as a practical upper bound rather than a validated pharmacological target in our system; for Arginase inhibitor 1, 10 µM was selected in line with concentrations used in human cell-based studies (10) and with the reported enzymatic IC₅₀ values in the low nanomolar range; and for the anti–IL-10 antibody, the maximum of 10 µg/mL corresponds to approximately 69 nM for a molecular weight of 145.7 kDa, which exceeds by more than two orders of magnitude the IL-10 concentrations attainable in these cultures and therefore provides a saturating molar excess for neutralization. The antibody preparation carried an endotoxin level below 1 EU/mg, corresponding to less than 0.01 EU/mL at the highest working concentration, so LPS-driven activation of the myeloid compartment was not a confounding factor. In the infiltration assay each compound was tested at five concentrations plus a vehicle-only control: 0.0625, 0.125, 0.25, 0.5, and 1 µM for C188-9; 0.001, 0.01, 0.1, 1, and 10 µM for tolfenamic acid and Arginase inhibitor 1; 0.001, 0.01, 0.1, 1, and 10 µg/mL for BT-063; and 0.0001, 0.001, 0.01, 0.1, and 1 µM for pexidartinib. Compounds were applied in the transwell system, and infiltration was evaluated by (i) direct enumeration of lower-chamber cells with an automated counter and (ii) flow cytometry of CD33^+^CD11b^+^ cells, with 10,000 events acquired per sample. For the bar graphs in Figures 5D and 5F, the CD33⁺CD11b⁺ frequency measured within the EpCAM−HLA-DR− singlet gate was converted to an absolute cell number by scaling it to the total number of cells recovered from that lower chamber, as determined by automated counting; the plotted values are therefore absolute cell numbers per chamber and are not bounded by the number of events acquired. In parallel, bright-field images of the lower chamber were reviewed for changes in organoid morphology, so that a reduction in recovered cells could be interpreted alongside the structural integrity of the chemoattractant compartment. Selected lead compounds were re-tested in organoids derived from other solid tumor types for confirmation.

### 2.10 Statistical analysis

Analyses were performed in GraphPad Prism 8. Data are presented as mean ± SD unless otherwise stated. Multiple groups were compared by one-way ANOVA with Tukey’s multiple-comparison test, except where stated otherwise in the figure legend: the marker × condition comparison in Figure 1C was analyzed by two-way ANOVA with Tukey’s multiple-comparison test, and the differentiated-versus-control comparison at each time point in Figure 1B by unpaired t test. *P* < 0.05 was considered significant (\**P* < 0.05, \*\**P* < 0.01, \*\*\**P* < 0.001, \*\*\*\**P* < 0.0001). Replicate numbers are reported in each figure legend, where n denotes independent biological replicates unless the legend states otherwise; in panels where the number of replicates differs between groups, the value applicable to each group is given in the corresponding legend. The proteome profiler array in Figure 1D was run once per condition and is reported descriptively without inferential statistics. The flow-cytometric enumeration in Figure 3C was acquired in duplicate; comparisons are shown, but given the small number of replicates they should be regarded as exploratory.

**Figure 1.**
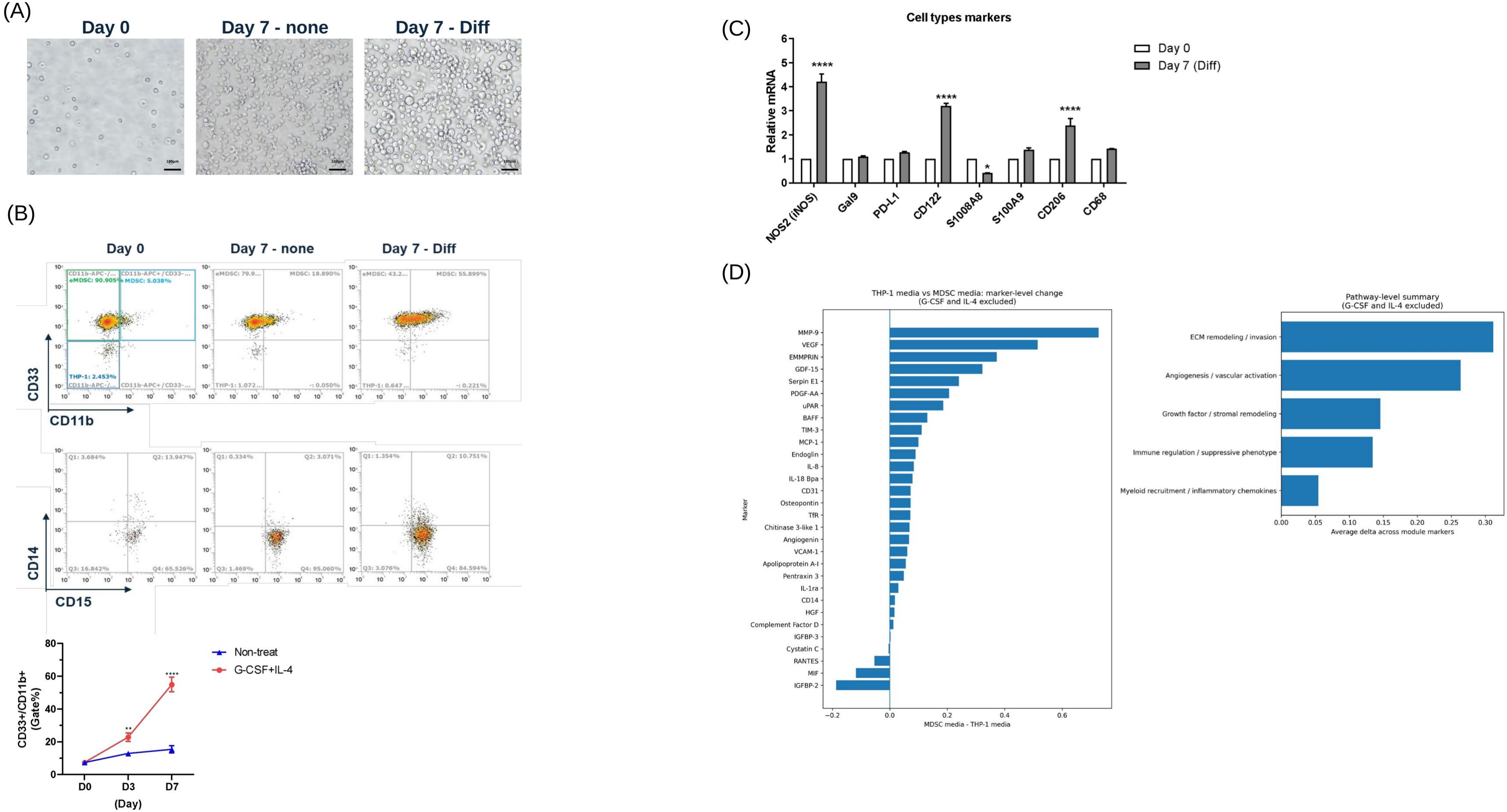
Generation and characterization of THP-1–derived MDSC-like cells induced by G-CSF and IL-4. **(A)** Representative bright-field images of THP-1 cells at Day 0, Day 7 (none; untreated control), and Day 7 (Diff; G-CSF + IL-4); scale bars, 100 µm. **(B)** Flow cytometry of myeloid/MDSC-associated phenotypes; representative plots showing CD33⁺CD11b⁺ double-positive populations and CD14 vs CD15 at Day 0 and Day 7 (none vs Diff); quadrant percentages show that the differentiated population is predominantly CD15⁺; the line graph summarizes the percentage of CD33⁺CD11b⁺ cells over time. **(C)** qRT–PCR of cell-type markers (*NOS2, Gal9, PD-L1, CD122, S100A8, S100A9, CD206, CD68*) at Day 0 vs Day 7 (Diff; G-CSF + IL-4), as relative mRNA normalized to a housekeeping gene. **(D)** Membrane-based proteome profiler cytokine array of day-7 culture supernatants (untreated control vs MDSC-differentiated THP-1); left, marker-level change (MDSC − untreated control, Δ); right, pathway-level summary of functionally grouped markers. G-CSF and IL-4 were excluded as differentiation-medium components. The line graph in (B) is mean ± SD (n = 6 at Day 0 and Day 7, n = 5 at Day 3; unpaired t test, differentiated versus untreated control at each time point). The qRT–PCR data in (C) are mean ± SD (n = 2 independent differentiation experiments, each measured in technical triplicate; two-way ANOVA with Tukey’s multiple-comparison test); given the small number of biological replicates, the comparisons in (C) should be regarded as exploratory. The array in (D) was run once per condition on a single membrane; plotted values are the means of the duplicate spots for each analyte, and the panel is shown as a descriptive screen without statistical testing.

## 3 Results

### 3.1 Generation and molecular/phenotypic validation of THP-1–derived MDSC-like cells

To establish a reproducible MDSC differentiation platform, THP-1 cells were cultured under G-CSF/IL-4 and compared with an untreated control (27). By day 7, the differentiation condition produced clear morphological changes, whereas untreated cultures retained baseline morphology (**Figure 1A**). Flow cytometry showed a progressive increase in the CD33^+^CD11b^+^ fraction over time in the G-CSF/IL-4 condition relative to control (**Figure 1B**). Within this fraction the great majority of cells were CD15^+^, with CD14 single-positive cells representing only a small minority (**Figure 1B**). This CD15 predominance was not induced by differentiation, however: undifferentiated THP-1 cells were already almost uniformly CD15⁺ at baseline (Figure 2B), so CD15 positivity reflects the parental THP-1 lineage rather than a G-CSF/IL-4-driven shift. The transcriptional program in (C) below, not the CD14/CD15 surface distribution, is therefore the more informative readout of the differentiation itself. Because the input population is already skewed by lineage rather than by differentiation, we did not further subdivide infiltrated cells by CD14/CD15 in the transwell assays below; infiltration is instead reported as the overall CD33⁺CD11b⁺ fraction (see 3.4).

**Figure 2.**
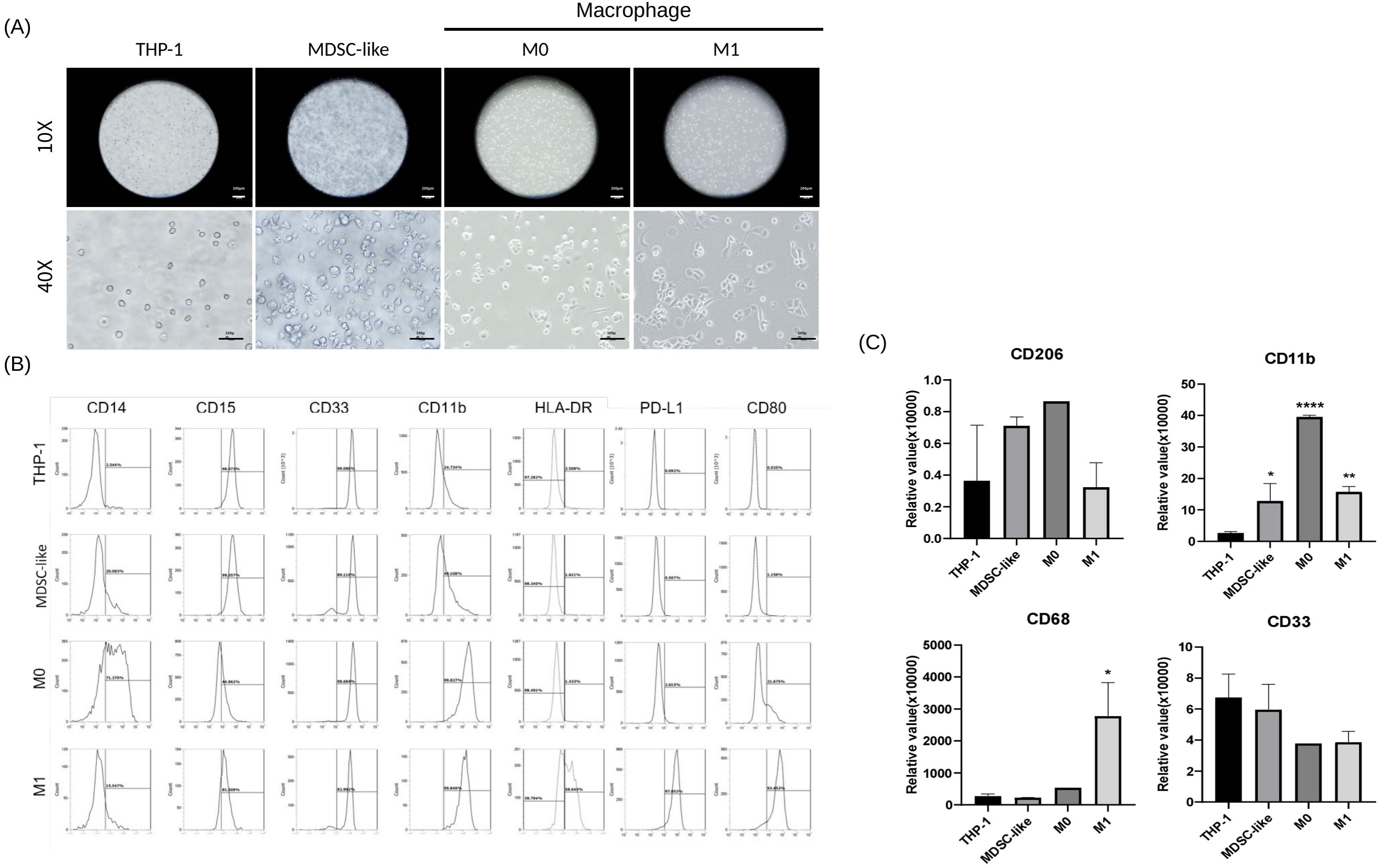
Distinct immunophenotypes of THP-1–derived MDSC-like cells versus M0/M1 macrophages. **(A)** Representative bright-field images of THP-1, MDSC-like cells, and M0/M1 macrophages at 10× (upper row) and 40× (lower row); scale bars in the 40× row, 100 µm. **(B)** Flow-cytometry histograms of CD14, CD15, CD33, CD11b, HLA-DR, PD-L1, and CD80 across conditions. **(C)** qRT–PCR of *CD206, CD11b, CD68*, and *CD33* across THP-1 (undifferentiated, untreated control), MDSC-like cells, M0, and M1. Mean ± SD; n differs between groups (THP-1, n = 8; MDSC-like, n = 4; M0, n = 2; M1, n = 4, each an independent differentiation experiment); one-way ANOVA with Tukey’s multiple-comparison test. \**P* < 0.05, \*\**P* < 0.01, \*\*\**P* < 0.001, \*\*\*\**P* < 0.0001.

At the transcriptional level, qRT–PCR of cell-type and immunoregulatory markers showed induction of a partial, monocytic-leaning program rather than uniform up-regulation of all canonical markers (**Figure 1C**): *NOS2* and *CD122* were significantly induced, together with *CD206*, while the increase in the alarmin *S100A9* did not reach significance and *S100A8* was significantly reduced; S100A9 is itself a STAT3-inducible driver of MDSC accumulation (35). This panel rests on two independent differentiation experiments, so the comparisons are exploratory and the direction of change is more informative than the exact significance level.

To profile the secreted phenotype, day-7 culture supernatants from MDSC-differentiated versus control THP-1 cells were analyzed by a membrane-based proteome profiler cytokine array (**Figure 1D**). In this single-membrane screen (values are duplicate-spot means), MDSC differentiation up-regulated a broad pro-tumorigenic secretome: the most strongly induced factors were MMP-9, VEGF, and EMMPRIN (CD147), together with additional ECM-remodeling and invasion mediators (uPAR, Serpin E1, Osteopontin, Chitinase-3-like-1) and angiogenic or vascular factors (Endoglin, Angiogenin, PDGF-AA, CD31, VCAM-1). The secretome was further enriched for myeloid-recruiting chemokines (MCP-1/CCL2, IL-8) and immunoregulatory or checkpoint-associated factors (GDF-15, TIM-3, IL-1ra, IL-18-binding protein, BAFF), whereas RANTES, MIF, and IGFBP-2 were reduced; G-CSF and IL-4 were excluded as differentiation-medium components. At the pathway level, ECM-remodeling/invasion and angiogenesis programs showed the greatest change, consistent with the reported capacity of MDSCs to promote tumor angiogenesis through MMP-9 (36). Consistent with a coordinated program, the up-regulated factors were predicted to be functionally associated in a STRING protein–protein interaction network centered on MMP9, IL-8 (CXCL8), and CCL2/MCP-1 (**Supplementary Figure S1**). Because the array was run once per condition, the secretome is presented as a descriptive screen without inferential statistics and was interpreted alongside the phenotypic and functional data. Thus, beyond surface-marker acquisition, MDSC-like cells adopt a secretory program combining ECM-remodeling, angiogenic, myeloid-recruiting, and immunoregulatory activities consistent with an MDSC-like functional state.

### 3.2 THP-1–derived MDSC-like cells are distinct from conventional M0/M1 macrophages

Because THP-1 cells are widely used for macrophage differentiation, we asked whether the MDSC condition simply yielded macrophage-like cells. In culture, MDSC-like cells remained largely in suspension with a rounded appearance, whereas M0 and M1 macrophages were adherent and spread (**Figure 2A**). Flow-cytometry histograms for CD14, CD15, CD33, CD11b, HLA-DR, PD-L1, and CD80 showed distinct surface-marker patterns across THP-1, MDSC-like, M0, and M1 conditions, indicating that MDSC-like cells are phenotypically separable from M0/M1 macrophages (**Figure 2B**). At the transcript level, *CD206*, *CD11b*, *CD68*, and *CD33* displayed condition-specific patterns: *CD11b* was highest in M0, *CD68* was highest in M1, while MDSC-like cells showed an intermediate profile (**Figure 2C**). In these comparisons CD11b differed significantly from undifferentiated THP-1 cells in all three differentiated conditions and CD68 was significantly raised in M1, whereas CD206 and CD33 did not differ significantly between conditions; the distinction between MDSC-like cells and M0/M1 macrophages therefore rests on the combination of morphology, surface-marker phenotype, and this partial transcriptional separation.

### 3.3 MDSC-like cells suppress T-cell responses in a cell-dose–dependent manner and through secreted factors

To assess immunosuppressive function, PBMC/T-cell clustering was evaluated in co-culture with MDSC-like cells at graded target:MDSC ratios. The response was not monotonic across the ratio series: at the lowest ratio, 1:0.25, cluster area was higher than in the T-cell–only control, whereas cluster area fell sharply at 1:0.5 and 1:1, and the statistical comparison is therefore drawn against the 1:0.25 condition rather than against T cells alone (**Figure 3A,B**). CM from MDSC-like cells suppressed clustering only at the highest concentrations, 75% and 100%, indicating that secreted factors contribute to suppression but with a threshold-like, concentration-dependent profile. Flow-cytometric enumeration showed reduced recovery of CD3^+^ and CD3^+^CD8^+^ populations under suppressive conditions, although these counts were acquired in duplicate and are reported as exploratory (**Figure 3C**).

**Figure 3.**
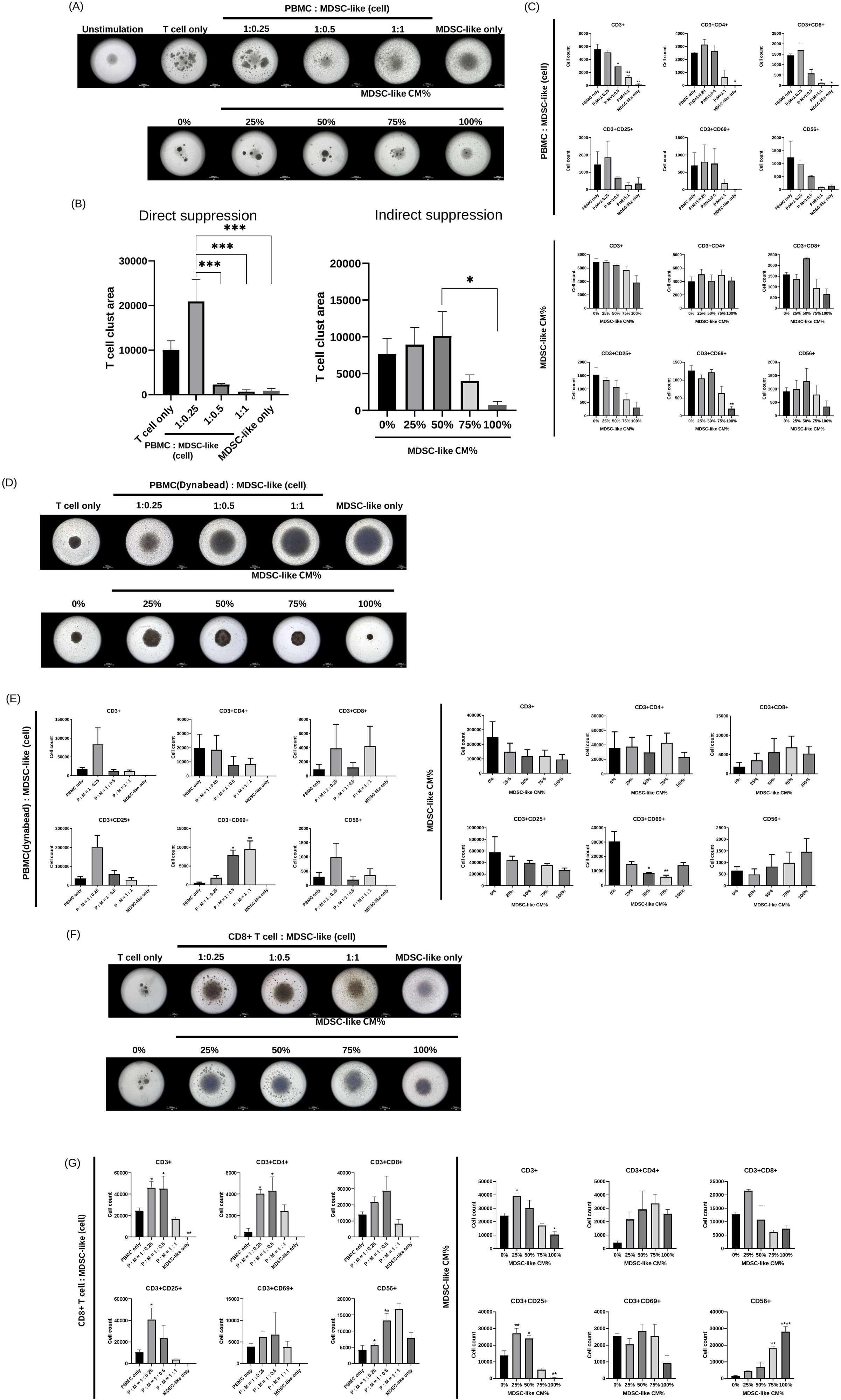
THP-1–derived MDSC-like cells suppress resting and activated human lymphocytes in a cell-dose–dependent manner and through secreted factors. **(A)** Representative bright-field images of T-cell clustering with resting PBMCs (unstimulated, T-cell–only, PBMC:MDSC-like at 1:0.25, 1:0.5, 1:1; MDSC-like-only control) and with increasing MDSC-like-cell conditioned medium (CM; 0–100%); images at 4×, scale bars 1000 µm. **(B)** Quantification of T-cell cluster area for the conditions in (A): direct (PBMC:MDSC-like) and indirect (CM%) suppression. Comparisons in the co-culture panel are drawn against the 1:0.25 condition. Mean ± SD; n = 4. **(C)** Flow-cytometric enumeration of CD3⁺, CD3⁺CD4⁺, CD3⁺CD8⁺, CD3⁺CD25⁺, CD3⁺CD69⁺, and CD56⁺ populations for the conditions in (A). Mean ± SD; n = 2; given the small number of replicates, the comparisons in (C) should be regarded as exploratory. **(D,E)** As in (A,C) but with anti-CD3/CD28 (Dynabead)-activated PBMCs: (D) representative images; (E) flow-cytometric enumeration. Mean ± SD; n = 3. **(F,G)** As in (A,C) but with negatively isolated CD8⁺ T cells: (F) representative images; (G) flow-cytometric enumeration. Mean ± SD; n = 3. In (C), (E), and (G), comparisons are drawn against the target-cell–only control (PBMC only or CD8⁺ T cell only) in the co-culture series and against 0% CM in the conditioned-medium series. \**P* < 0.05, \*\**P* < 0.01, \*\*\**P* < 0.001.

Because MDSC-like cells and targets shared the same well, these experiments do not distinguish cell-contact–dependent suppression from suppression by locally secreted factors. What they establish is that suppression scales with MDSC dose in direct co-culture and that cell-free CM reproduces part of the effect.

To test whether suppression extends to activated effectors, the same assays were performed with anti-CD3/CD28 Dynabead-activated PBMCs (**Figure 3D,E**) and with negatively isolated CD8^+^ T cells (**Figure 3F,G**). In both settings, CD3⁺ recovery was lowest at the highest MDSC ratios and CM concentrations, consistent with the resting-PBMC result above; in the CD8⁺ T-cell setting, recovery first rose significantly above the T-cell–only control at the 1:0.25 and 1:0.5 ratios, and at 25% CM, before falling at the highest doses, mirroring the non-monotonic profile seen in the cluster-area data (**Figure 3B**). The response across individual markers was not uniformly suppressive, however, and its direction depended on both the marker and the assay format. In the CD8⁺ T-cell setting, CD3⁺CD25⁺ recovery rose above the T-cell–only control at the 1:0.25 ratio and at 25% and 50% CM before falling at the highest CM concentrations, and CD56⁺ recovery rose with both MDSC ratio and CM concentration. In the Dynabead-activated PBMC setting, by contrast, CD3⁺CD69⁺ recovery rose with increasing MDSC ratio but was reduced by CM at intermediate concentrations (50% and 75%). This non-monotonic, marker-dependent pattern indicates that MDSC-like cells and their secreted products modulate lymphocyte activation state rather than uniformly suppressing recovery at these doses, and it argues for functional readouts such as IFN-γ production or proliferation, rather than cell recovery alone, in future iterations of this assay. Collectively, THP-1–derived MDSC-like cells exert functional immunosuppression on resting and activated human lymphocytes, with contributions from both cell dose in co-culture and secreted factors.

### 3.4 A Matrigel-coated transwell assay quantifies MDSC infiltration toward CRC organoids and CAFs

We next established a transwell assay to quantify MDSC infiltration toward tumor and stromal cues. MDSC-like cells were seeded into the upper insert, separated from the lower chamber by a Matrigel-coated membrane with 5-µm pores, with the lower chamber containing medium only, organoids only, CAFs only, or organoids + CAFs (**Figure 4A**). Cells recovered from the lower chamber showed condition-dependent differences in infiltration (**Figure 4B**), and flow cytometry, gated on singlets and EpCAM−HLA-DR− events to exclude organoid-derived epithelial cells and antigen-presenting/stromal cells, showed that a substantial fraction of infiltrated cells were CD33^+^CD11b^+^ (**Figure 4C**).

**Figure 4.**
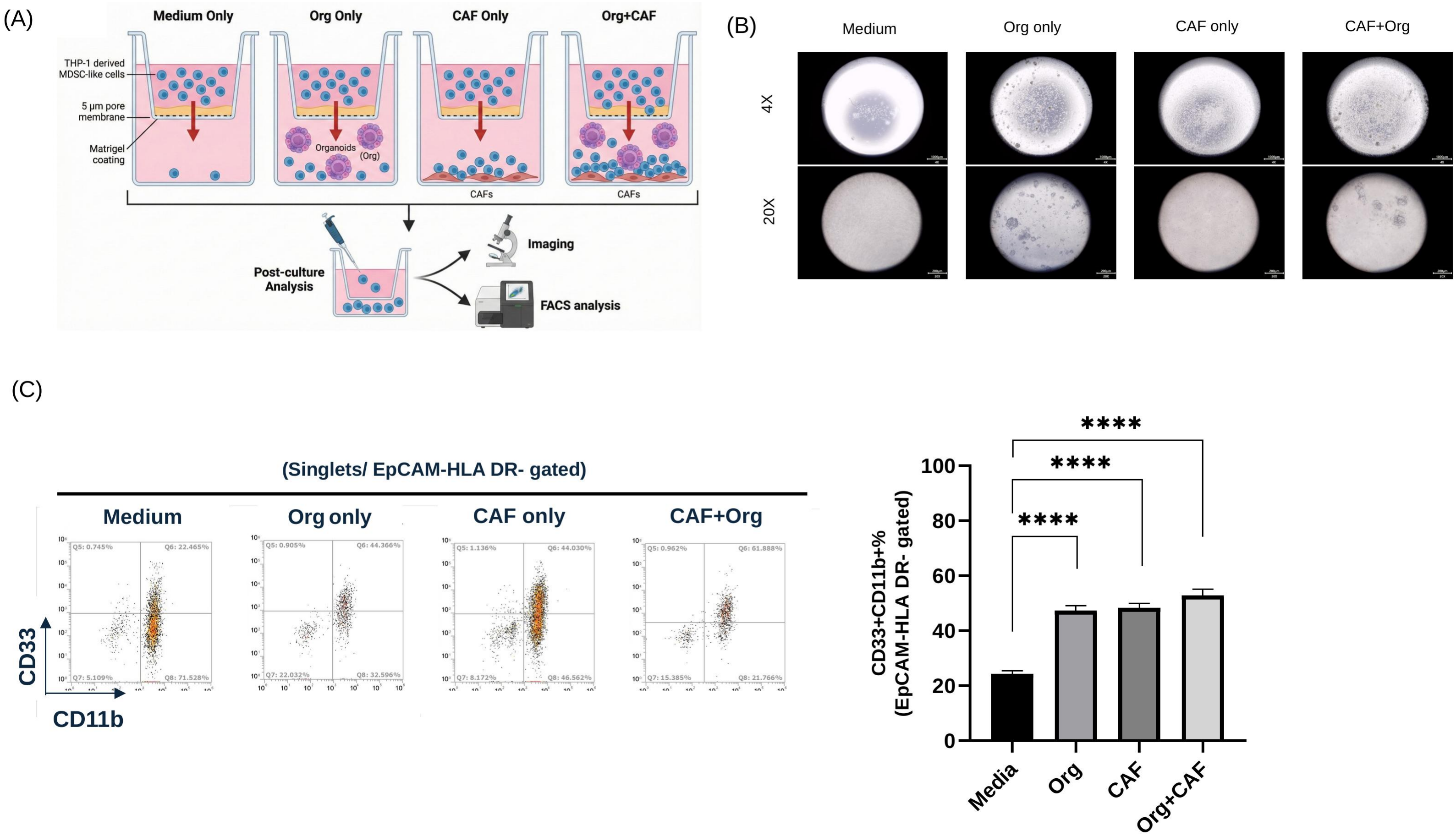
A Matrigel-coated transwell assay quantifies MDSC infiltration toward CRC organoids and/or CAFs. **(A)** Schematic: MDSC-like cells in the upper insert over a Matrigel-coated 5-µm membrane; lower chamber with medium, organoids (Org), CAFs, or Org + CAF. **(B)** Representative images of lower-chamber cells per condition at 4× (upper row) and 20× (lower row); scale bars, 1000 µm and 200 µm, respectively. **(C)** Flow-cytometric quantification of infiltrated CD33⁺CD11b⁺ cells across conditions, gated on singlets and EpCAM−HLA-DR− events to exclude organoid-derived epithelial cells and antigen-presenting/stromal cells. Mean ± SD; n = 3. \*\*\*\**P* < 0.0001 versus medium; pairwise comparisons among Org, CAF, and Org+CAF were tested and were not significant (brackets not shown). Panel (A) was created with BioRender.com.

Organoids alone, CAFs alone, and organoids together with CAFs each significantly increased the CD33^+^CD11b^+^ fraction of cells recovered from the lower chamber relative to medium alone. The three chemoattractant conditions did not differ significantly from one another: CAFs alone were as effective as organoids alone at driving infiltration in this assay, and combining the two cues produced no further increase over either alone. This pattern does not support tumor-epithelial cues as a selective or dominant driver of infiltration in this system; rather, MDSC-like cells responded similarly to the organoid and the stromal compartment, and the assay is better interpreted as detecting a general increase in myeloid chemoattraction contributed by either compartment, alone or combined. This is consistent with the myeloid-recruiting chemokines (MCP-1/CCL2, IL-8) identified in the MDSC-like secretome (Figure 1D) and with reports that tumor cells and CAFs can each produce monocyte-recruiting chemokines (37, 38), including CXCL8/IL-8 (39).

### 3.5 Drug profiling identifies tolfenamic acid as a compound that reduces CD33⁺CD11b⁺ recovery without overt cytotoxicity

We first profiled candidate agents for cytotoxicity in monocultures of CRC organoids, MDSC-like cells, and CCD-18Co CAFs (**Figure 5A**). C188-9 (anti-STAT3) showed MDSC-selective cytotoxicity (IC₅₀ ≈ 1.77 µM) with no measurable effect on organoids or CAFs. Pexidartinib (anti–c-Kit) was potent against MDSC-like cells (IC₅₀ ≈ 3.49 µM) and also produced a partial, dose-dependent decline in CAF and organoid viability that did not cross 50% within the tested range (IC₅₀ > 10 µM for both), indicating limited selectivity; because these two IC₅₀ values were not directly observed within the concentrations tested, they are reported here as a lower bound rather than a point estimate. BT-063 (anti–IL-10), tolfenamic acid (anti-COX-2), and Arginase inhibitor 1 were not overtly cytotoxic to any of the three cell types over the tested range.

**Figure 5.**
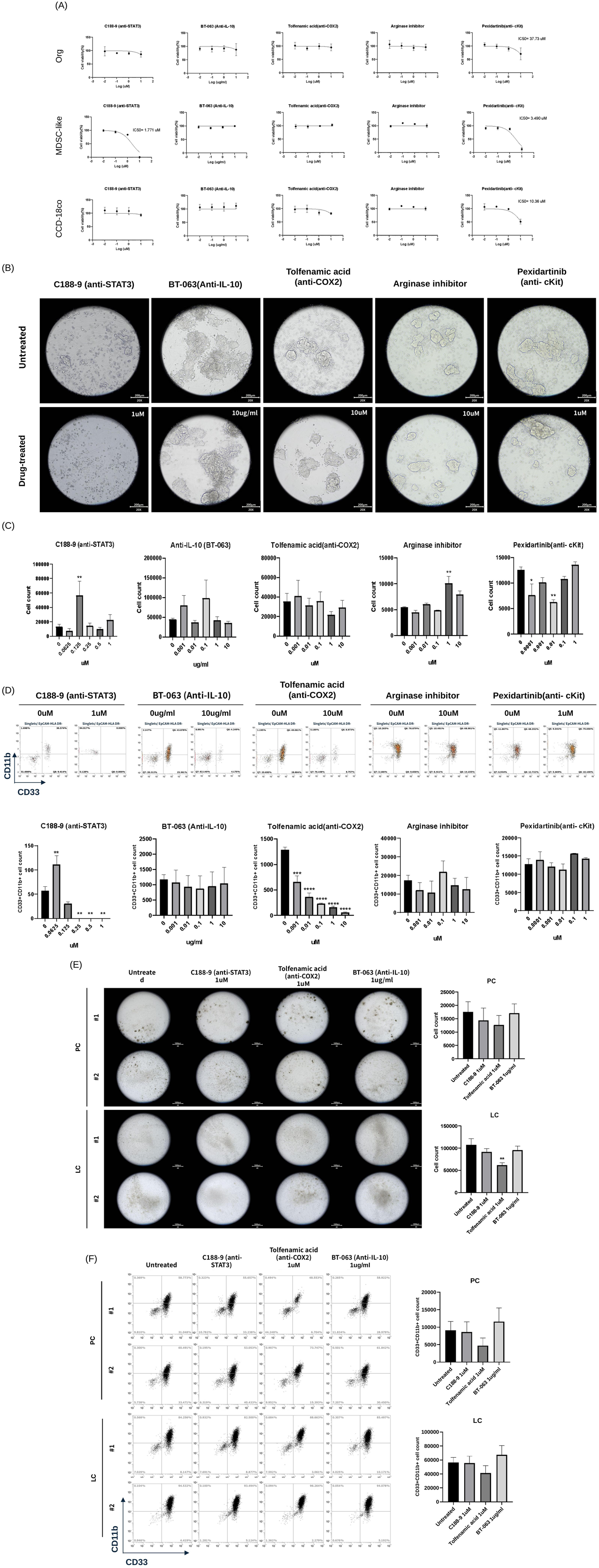
Screening of MDSC-targeting agents for selective cytotoxicity and inhibition of MDSC infiltration in a CRC organoid–CAF transwell model, with cross-tumor-type testing in pancreatic and lung cancer organoids. **(A)** IC₅₀ profiling in monocultures of CRC organoids (Org), MDSC-like cells, and CCD-18Co CAFs (CAF) for C188-9 (anti-STAT3), BT-063 (anti–IL-10), tolfenamic acid (anti-COX-2), Arginase inhibitor 1, and pexidartinib (anti–c-Kit); viability by CellTiter-Glo 3D with nonlinear regression; four concentrations spanning 0.01–10 µM (0.01–10 µg/mL for BT-063). n = 6. **(B)** Representative bright-field images showing infiltration in drug-treated versus untreated (control) conditions; note the loss of compact organoid structure in the C188-9–treated chamber, which is absent from the other treatment arms. Images in (B) at 20× (scale bars, 200 µm) and in (E) at 4× (scale bars, 1000 µm). Untreated denotes the vehicle-only control throughout (B, E, F). **(C)** Direct enumeration of lower-chamber cells across concentrations (supporting readout). n = 6. **(D)** Flow cytometry of infiltrated CD33⁺CD11b⁺ cells across concentrations; concentrations as listed in Section 2.9. Significance is shown versus the vehicle-only control within each compound arm. n = 3. **(E,F)** Testing in organoids derived from other solid tumor types for the down-selected agents (C188-9 1 µM, tolfenamic acid 1 µM, BT-063 1 µg/mL): PC, pancreatic cancer organoids; LC, lung cancer organoids; #1 and #2 denote two independent patient-derived organoid lines per tumor type (LC#1, squamous cell carcinoma; LC#2, adenocarcinoma; see Supplementary Table S4). (E) imaging and direct counts; (F) flow cytometry of CD33⁺CD11b⁺ cells. Mean ± SD; n = 2 organoid lines per tumor type. \*\**P* < 0.01, \*\*\**P* < 0.001.

We then tested whether these agents modulate MDSC infiltration in the transwell system. By flow cytometry of infiltrated CD33^+^CD11b^+^ cells—the more phenotype-resolved readout— tolfenamic acid significantly reduced infiltration at every concentration tested, from 0.001 to 10 µM, with the reduction deepening monotonically across the range (\*\*\**P* < 0.001 at 0.001 µM; \*\*\*\**P* < 0.0001 at 0.01–10 µM), at concentrations that were not cytotoxic to MDSC-like cells, organoids, or CAFs (**Figure 5D**). BT-063 and Arginase inhibitor 1 showed no consistent inhibition, and pexidartinib showed no concentration-dependent reduction. Direct lower-chamber cell counts were more variable and, for several compounds, non-monotonic, and are therefore presented as a supporting readout (**Figure 5C**).

C188-9 requires separate treatment. Its concentration–response profile was non-monotonic and differed between the two readouts. By flow cytometry, recovered CD33⁺CD11b⁺ counts rose significantly at 0.0625 µM and then fell to essentially zero at 0.25 µM and above, whereas by direct enumeration the significant rise occurred at 0.125 µM and counts at 0.25–1 µM remained close to the untreated control rather than falling to zero. Neither profile is consistent with graded inhibition of migration. Two observations argue against interpreting this as an anti-trafficking effect. First, C188-9 is selectively cytotoxic to MDSC-like cells, so the loss of recoverable cells at the higher concentrations overlaps with the concentration range in which viability begins to decline. Second, bright-field imaging showed that the few organoid clusters visible in the C188-9 untreated well were largely absent after treatment, leaving dispersed cells and debris; organoid clusters were more abundant in the untreated wells of the other four compound arms (**Figure 5B**). Because the organoid compartment is the source of the chemotactic signal in this assay, its structural disruption changes the stimulus itself. The reduction in recovered MDSC-like cells under C188-9 therefore cannot be attributed to inhibition of migration, and C188-9 is reported here only as a compound with MDSC-selective cytotoxicity.

Finally, to test whether the infiltration-inhibitory effect of tolfenamic acid extends beyond the CRC setting, the three down-selected agents (C188-9 1 µM, tolfenamic acid 1 µM, BT-063 1 µg/mL) were tested against organoids derived from two other solid tumor types—pancreatic cancer (PC) and lung cancer (LC), each represented by two independent patient-derived lines (**Figure 5E,F**). The two lung cancer lines were biologically distinct: LC#1 was a squamous cell carcinoma from a treatment-naive patient with wild-type *EGFR*, whereas LC#2 was an acinar-predominant adenocarcinoma carrying *EGFR* L858R from a patient who had received adjuvant pemetrexed/carboplatin (Supplementary Table S4). By direct lower-chamber counts, tolfenamic acid significantly reduced infiltration toward LC organoids and produced a reduction of the same direction but smaller magnitude toward PC organoids that did not reach significance (**Figure 5E**). By flow cytometry, tolfenamic acid reduced CD33^+^CD11b^+^ cell counts in both tumor types, but neither reduction reached significance with the two lines tested (**Figure 5F**). The cross-tumor data are therefore consistent with the CRC result in direction but are, at present, statistically supported only for LC organoids by direct counting; because the two LC lines differ in histology, stage, driver-mutation status, and treatment history, the concordant direction of the effect is not attributable to a single tumor context.

Collectively, these results define a workflow that pairs selective-cytotoxicity profiling with a functional measurement of MDSC infiltration in a CRC organoid–CAF microenvironment, and they identify COX-2 inhibition (tolfenamic acid) as the one intervention in this panel that reduced infiltration at concentrations without measurable cytotoxicity.

## 4 Discussion

We describe an integrated, human-cell-based in vitro workflow that couples generation of THP-1–derived MDSC-like cells with functional immunosuppression assays and, centrally, a quantitative transwell assay of MDSC infiltration into a CRC organoid–CAF microenvironment. The workflow yields two complementary readouts of infiltration obtained from the same wells, automated cell counting and flow cytometry of the infiltrated population, and links a compound’s selective cytotoxicity to its effect on MDSC migration within a single experimental system.

Three observations stand out. First, the G-CSF/IL-4 condition yielded a myeloid population that secreted a pro-angiogenic, ECM-remodeling program enriched for myeloid-recruiting chemokines (MCP-1/CCL2, IL-8) and immunoregulatory factors (GDF-15, TIM-3, IL-1ra), and that suppressed both resting and activated human lymphocytes, consistent with an MDSC-like state while differing from M0/M1 macrophages. Second, both CRC organoids and CAFs, independently, increased the CD33^+^CD11b^+^ fraction of infiltrating cells relative to medium alone, and combining the two cues produced no further increase over either alone. This argues against a model in which tumor-epithelial cues are uniquely or predominantly responsible for MDSC-like cell recruitment in this system: the stromal compartment alone was as potent a chemoattractant as the organoid compartment alone. This is broadly consistent with the myeloid-recruiting chemokines identified in the MDSC-like secretome (Figure 1D) and with reports that both tumor cells and CAFs can produce CCL2 and other monocyte-recruiting chemokines (37). CAFs have been shown to be independently sufficient to recruit CCR2⁺ monocytes via CCL2 and polarize them toward an MDSC-like phenotype in other solid tumors (40), and tumor cells and CAFs in CRC specifically draw on markedly redundant chemokine networks (CCL2–CCR2, CXCL–CXCR2) for myeloid recruitment (41), which may explain why combining both compartments did not further increase infiltration beyond either alone. Within the limits of this surrogate model—CCD-18Co activation markers were not assessed— CAFs are therefore better regarded here as an independent source of chemoattraction than as mere modulators of an organoid-driven signal (42). Third, in the screening arm, COX-2 inhibition (tolfenamic acid) gave the only concentration-dependent reduction of infiltration that reached significance at every concentration tested and occurred at concentrations without measurable cytotoxicity to MDSC-like cells, organoids, or CAFs, which is the profile expected of a trafficking-directed rather than a cytoreductive effect; this is consistent with evidence that COX-2/PGE2 signaling both drives MDSC differentiation and sustains their CXCR4-dependent recruitment into tumors (43, 44). Notably, tolfenamic acid’s anti-infiltration activity was not restricted to the CRC setting: a reduction of the same direction was seen in independently derived pancreatic and lung cancer organoids, reaching significance in lung cancer organoids by direct counting. Because the two lung cancer lines differed in histological subtype (squamous cell carcinoma versus adenocarcinoma), stage, *EGFR* status, and prior treatment, the concordance is unlikely to reflect a single tumor context.

The behavior of C188-9 illustrates why the imaging readout matters. STAT3 activity in the hematopoietic compartment restrains anti-tumor immunity (45), and C188-9 was the most selective cytotoxic agent in the panel against MDSC-like cells. Its apparent suppression of infiltration, however, coincided with loss of organoid architecture in the lower chamber and with the concentration range in which MDSC viability declines. Because the organoid is the chemoattractant source, disruption of the organoid changes the stimulus rather than the migratory response, and a lower cell count in that setting is uninterpretable as anti-trafficking activity. We therefore report C188-9 as MDSC-selectively cytotoxic and explicitly do not claim an effect on migration. More generally, in organoid-based migration assays a viability control and a morphological check on the attractant compartment should be treated as a required part of the readout rather than an optional addition.

Several limitations temper these conclusions. THP-1–derived cells are a tractable surrogate but do not fully recapitulate primary human MDSCs (5, 6); the MDSC identity here rests on phenotype and partial transcriptional and secretome signatures rather than direct measurement of arginase or ROS activity, and the secretome data come from a single unreplicated array membrane per condition, so the individual analyte changes await confirmation by a quantitative, replicated assay. T-cell suppression was non-monotonic, with low target:MDSC ratios and intermediate CM concentrations failing to suppress, indicating that quantitative thresholds need careful definition; and because targets and MDSC-like cells shared the same well, the co-culture format cannot separate contact-dependent from locally secreted mechanisms, which would require a transwell-separated suppression assay. The suppression assays also rest on PBMCs from a single lung cancer patient, whose circulating lymphocytes may already be tumor-conditioned, so donor-to-donor variability and comparison with cells from healthy donors remain untested. Because some lead compounds (e.g., C188-9) are cytotoxic to MDSC-like cells at assay-relevant concentrations and also disrupt organoid architecture, reduced infiltration must be distinguished from reduced viability and from loss of the chemoattractant compartment. The qRT–PCR panel in Figure 1C rests on two independent differentiation experiments and the flow-cytometric enumeration in Figure 3C was acquired in duplicate, so the comparisons in both panels are exploratory; the proteome profiler array in Figure 1D was run once per condition and is reported descriptively. The EpCAM−HLA-DR− pre-gating strategy used to exclude organoid and antigen-presenting cells from the infiltration readout (Figures 4C, 5D) has not yet been verified with fluorescence-minus-one controls. The granulocytic (CD15^+^) population also warrants caution, since polymorphonuclear MDSCs and tumor-associated neutrophils overlap phenotypically and functionally (46, 47). The cross-tumor testing rests on two organoid lines per tumor type and reached significance only for lung cancer organoids by direct counting; the two lung cancer lines also differed in histology and in prior systemic treatment, so their responses were pooled across heterogeneous tumor backgrounds. Finally, the static transwell model lacks vasculature and circulating immune dynamics. Confirmatory experiments—arginase/ROS readouts, viability-controlled and chemotaxis-specific infiltration assays, FMO-verified EpCAM−HLA-DR− pre-gating, and increased replication of exploratory datasets—would further strengthen the mechanistic and translational claims, in line with current recommendations for MDSC nomenclature and characterization (5).

In summary, this study provides a Matrigel-coated transwell assay in which the infiltration of THP-1–derived MDSC-like cells toward CRC organoids and CAFs can be quantified by two complementary readouts from the same wells, automated cell counting and flow cytometry, in a system built from human cells, although Matrigel and serum components in the culture system are of non-human origin. Using this assay we show that both tumor-epithelial and stromal cues increase myeloid infiltration, without evidence of synergy between the two, and we identify tolfenamic acid as an agent that reduces MDSC infiltration in a concentration-dependent manner without measurable cytotoxicity, with an effect of the same direction in pancreatic and lung cancer organoids. The assay also distinguishes this profile from that of C188-9, whose apparent effect on infiltration is confounded by cytotoxicity and by disruption of the organoid compartment, which illustrates the kind of discrimination the platform is designed to provide during early candidate evaluation.

## Supporting information

Supplementary Table S3. Compounds used for drug profiling

Supplementary Table S4. Clinicopathological characteristics of organoid lines

Supplementary Table S1. qRT-PCR primer sequences

Supplementary Table S2. Flow cytometry antibodies

Supplementary Figure S1. STRING protein-protein interaction network of secreted factors

## Data Availability Statement

The original contributions presented in the study are included in the article and Supplementary Material; further inquiries can be directed to the corresponding author. No datasets were deposited to a public repository, as this study did not generate sequencing or omics datasets requiring repository deposition (qRT–PCR, flow cytometry, and proteome array data are summarized within the figures).

## Ethics Statement

The studies involving human participants were reviewed and approved by the Institutional Review Boards of CHA Bundang Medical Center, CHA University (2020-04-019), Gangnam Severance Hospital, Yonsei University Health System (3-2017-0369), and Seoul National University Bundang Hospital (B-2305-828-302). The participants provided their written informed consent to participate in this study.

## Author Contributions

Y-HG: investigation, formal analysis. DOK: writing – review and editing. PLN: investigation, formal analysis, methodology. HJK: investigation (MDSC differentiation experiments). EJK: investigation (drug testing). YS: investigation (drug testing). DUL: investigation (drug testing). D-YH: supervision, writing – review and editing. JY: supervision, writing – review and editing. WY: conceptualization, writing – original draft, supervision, project administration. All authors contributed to the article and approved the submitted version.

## Acknowledgments

The authors used Claude (Anthropic; model claude-opus-5; https://claude.ai) for manuscript preparation and English language editing. The AI was not used to generate or interpret experimental data. All authors reviewed the content and take full responsibility for it.

## Supplementary Material

**Supplementary Figure S1.** STRING protein–protein interaction network of the secreted factors increased in MDSC-differentiated versus control THP-1 cells (Figure 1D), centered on MMP9, IL-8 (CXCL8), CCL2/MCP-1, SERPINE1, and VCAM1; red-outlined nodes denote reduced factors (RANTES/CCL5, MIF, Cystatin C, IGFBP-2).

**Supplementary Table S1.** qRT–PCR primer sequences.

**Supplementary Table S2.** Flow-cytometry antibodies: target, fluorochrome, clone, host/isotype, supplier, and catalog number, grouped by panel, with matched isotype controls listed separately.

**Supplementary Table S3.** Compounds used for drug profiling: name, nominal target, supplier, catalog number, solvent, and stock concentration.

**Supplementary Table S4.** Clinicopathological characteristics of the patient-derived organoid lines: tumor type, histology, sex and age, stage, driver-mutation status, prior therapy, and source institution with the corresponding IRB approval number. NA indicates information not released by each source institution under its data-transfer and personal-information protection policy.

