## Supplementary Table S3. Compounds used for drug profiling for "A quantitative MDSC infiltration assay in a colorectal cancer organoid-stromal microenvironment for immuno-oncology candidate evaluation"

*mAb, monoclonal antibody; NSAID, non-steroidal anti-inflammatory drug; IC₅₀, half-maximal inhibitory concentration; DMSO, dimethyl sulfoxide. Arginase inhibitor 1 was obtained from MedChemExpress; all other compounds were purchased from Selleckchem (Houston, TX, USA).*

| **No.** | **Compound name** | **Nominal target** | **Supplier** | **Cat. no.** | **Solvent / vehicle** | **Stock conc.** | **Notes** |
| --- | --- | --- | --- | --- | --- | --- | --- |
| 1 | C188-9 | STAT3 inhibitor | Selleckchem | S8605 | DMSO | 10 mM | See manuscript reference list for primary literature on this compound class |
| 2 | BT-063 biosimilar  (anti–IL-10 mAb) | IL-10 neutralization | Selleckchem | A2946 | Sterile PBS  (pH 7.2–7.4) | 5.139 mg/mL | Human IgG1; CHO-expressed; purity 99%; endotoxin <1 EU/mg |
| 3 | Tolfenamic acid | COX-2 inhibitor | Selleckchem | S1959 | DMSO | 10 mM | NSAID; ref COX-2 IC₅₀ 13.49 µM (LPS-stimulated canine DH82 monocyte/macrophage) |
| 4 | Arginase inhibitor 1 | Arginase inhibitor | MedChemExpress | E1337 | DMSO | 10 mM | Enzymatic IC₅₀ in low nM range |
| 5 | Pexidartinib (PLX3397) | c-Kit / CSF-1R inhibitor | Selleckchem | S7818 | DMSO | 10 mM | Potent against MDSC-like cells but also reduced CAF and organoid viability at higher concentrations (limited selectivity); also inhibits CSF1R |
