## Supplementary Table S4. Clinicopathological characteristics of organoid lines for "A quantitative MDSC infiltration assay in a colorectal cancer organoid-stromal microenvironment for immuno-oncology candidate evaluation"

**Supplementary Table S4. Clinicopathological characteristics of the patient-derived organoid lines.**

*NSCLC, non-small-cell lung cancer; ADC, adenocarcinoma; TNM, tumor–node–metastasis; EGFR, epidermal growth factor receptor; KRAS, Kirsten rat sarcoma viral proto-oncogene; ALK, anaplastic lymphoma kinase; ROS1, c-ros oncogene 1; BRAF, B-Raf proto-oncogene; PD-L1, programmed cell death ligand-1; NA, not available (information not released by each source institution under its data-transfer and personal-information protection policy). All specimens were provided in de-identified form; no personal identifiers are included.*

| **Line** | **Internal ID** | **Tumor type** | **Histology** | **Sex / Age** | **Stage (TNM)** | **Molecular features** | **Prior therapy** | **Source institution / IRB** |
| --- | --- | --- | --- | --- | --- | --- | --- | --- |
| CRC | CRC 22-013 | Colorectal cancer | Adenocarcinoma (ADC) | F / 79 | T4b N2b M0 | NA | NA | CHA Bundang Medical Center, CHA University (IRB 2020-04-019) |
| PC#1 | hPC-21-016 | Pancreatic cancer | Ductal adenocarcinoma,  moderately differentiated | M / 73 | IB | NA | NA | Gangnam Severance Hospital, Yonsei University Health System (IRB 3-2017-0369) |
| PC#2 | hPC-21-023 | Pancreatic cancer | NA | M / 62 | NA | NA | NA | Gangnam Severance Hospital, Yonsei University Health System (IRB 3-2017-0369) |
| LC#1 | hLC-22-019 | Lung cancer  (NSCLC) | Squamous cell carcinoma | M / 81 | IIA  (T2b N0 M0) | No mutation detected in EGFR, KRAS, ALK, ROS1, or BRAF | Current smoker; none | Seoul National University Bundang Hospital (IRB B-2305-828-302) |
| LC#2 | hLC-23-002_BS | Lung cancer  (NSCLC) | Adenocarcinoma,  acinar predominant | M / 71 | IIIA  (T2b N2 M0) | EGFR L858R (exon 21) positive; ALK negative; ROS1 negative; PD-L1 weak positive (1%); KRAS not done; BRAF not done | Former smoker;  adjuvant pemetrexed/carboplatin | Seoul National University Bundang Hospital (IRB B-2305-828-302) |
