## Supplementary Table S1. qRT-PCR primer sequences for "A quantitative MDSC infiltration assay in a colorectal cancer organoid-stromal microenvironment for immuno-oncology candidate evaluation"

*All primers were used at an annealing temperature of 58°C. NOS2 is the HGNC-approved gene symbol; the protein-level synonym iNOS is given in parentheses for clarity. GAPDH was used as the housekeeping reference gene.*

| **No.** | **Target gene** | **Direction** | **Sequence (5′→3′)** | **Annealing (°C)** |
| --- | --- | --- | --- | --- |
| 1 | **NOS2 (iNOS)** | Forward | CGGTGCTGTATTTCCTTACGAGGCGAAGAAGG | **58** |
|  |  | Reverse | GGTGCTGCTTGTTAGGAGGTCAAGTAAAGGGC |  |
| 2 | **GAL9** | Forward | CCGAGGAGAGGAAGACACAC | **58** |
|  |  | Reverse | CAGGAAGCAGAGGTCAAAGG |  |
| 3 | **PD-L1** | Forward | CATGACCTACTGGCATTTGCT | **58** |
|  |  | Reverse | CCTTGGGAACCGTGACAGTA |  |
| 4 | **CD122** | Forward | GGACTTCAAGCCCTTTGAGA | **58** |
|  |  | Reverse | GTGGACAACTTGGAGGGAGA |  |
| 5 | **S100A8** | Forward | GCTAGAGACCGAGTGTCCTCA | **58** |
|  |  | Reverse | AGACGTCTGCACCCTTTTTC |  |
| 6 | **S100A9** | Forward | AAAGAGCTGGTGCGAAAAGA | **58** |
|  |  | Reverse | GTCCAGGTCCTCCATGATGT |  |
| 7 | **CD206** | Forward | GGGCAGTGAAAGCTTATGGA | **58** |
|  |  | Reverse | TCTGGTAGGAAACGCTGGTC |  |
| 8 | **CD68** | Forward | AGGCTGGCTGTGCTTTTCT | **58** |
|  |  | Reverse | TTTTTGTGAGGACAGTCATTCC |  |
| 9 | **CD11b** | Forward | CACCCCATCTTCCCGGAAAA | **58** |
|  |  | Reverse | CAGCATATTTCACCGGCAGC |  |
| 10 | **CD33** | Forward | ATCCTCATCCCTGGCACTCT | **58** |
|  |  | Reverse | TCCAGCGAACTTCACCTGAC |  |
| 11 | **GAPDH** | Forward | GGTGGTCTCCTCTGACTTCAACA | **58** |
|  |  | Reverse | GTTGCTGTAGCCAAATTCGTTGT |  |
