## Supplementary Table S2. Flow cytometry antibodies for "A quantitative MDSC infiltration assay in a colorectal cancer organoid-stromal microenvironment for immuno-oncology candidate evaluation"

**Supplementary Table S2. Antibodies used for flow cytometry.**

*Antibodies are grouped by panel. Within the Myeloid panel, markers sharing a fluorochrome (e.g., FITC on CD15 and PD-L1; APC on CD11b and CD80) were acquired as single-parameter histograms in separate tubes rather than co-stained in one multicolor panel (see Figure 2B); markers requiring simultaneous two- or four-color acquisition (e.g., CD33/CD11b, CD14/CD15, or CD33/CD11b/EpCAM/HLA-DR for the infiltration assays) use non-overlapping fluorochromes within that combination. All isotype controls are matched to the host species, isotype, and fluorochrome of the corresponding primary antibody.*

*Cat. no. = catalogue number.*

| **Panel** | **Target** | **Fluorochrome** | **Clone** | **Host / isotype** | **Supplier** | **Cat. no.** |
| --- | --- | --- | --- | --- | --- | --- |
| **Myeloid** | CD33 | PE | WM53 | Mouse IgG1, κ | BioLegend | 303404 |
|  | CD11b | APC | ICRF44 | Mouse IgG1, κ | BioLegend | 301350 |
|  | CD14 | PE/Cyanine7 | 63D3 | Mouse IgG1, κ | BioLegend | 367112 |
|  | CD15 (SSEA-1) | FITC | W6D3 | Mouse IgG1, κ | BioLegend | 323004 |
|  | HLA-DR | Pacific Blue | LN3 | Mouse IgG2b, κ | BioLegend | 327016 |
|  | PD-L1 (CD274) | FITC | MIH3 | Mouse IgG1, κ | BioLegend | 393606 |
|  | CD80 | APC | 2D10 | Mouse IgG1, κ | BioLegend | 305206 |
| **Lymphocyte** | CD3 | APC | UCHT1 | Mouse IgG1, κ | BioLegend | 300412 |
|  | CD4 | Brilliant Violet 605 | RPA-T4 | Mouse IgG1, κ | BD Biosciences | 562658 |
|  | CD8a | FITC | RPA-T8 | Mouse IgG1, κ | BD Biosciences | 557085 |
|  | CD25 | Brilliant Violet 421 | Clone 2A3 | Mouse IgG1, κ | BD Biosciences | 564033 |
|  | CD69 | Brilliant Violet 711 | FN50 | Mouse IgG1, κ | BioLegend | 310944 |
|  | CD56 (NCAM) | Brilliant Violet 421 | HCD56 | Mouse IgG1, κ | BioLegend | 318328 |
| Epithelial | CD326 (EpCAM) | PE-Cyanine5.5 | 9C4 | Mouse IgG2b, κ | BioLegend | 324214 |

**Isotype controls**

| **Matched to** | **Fluorochrome** | **Clone** | **Host / isotype** | **Supplier** | **Cat. no.** |
| --- | --- | --- | --- | --- | --- |
| CD33-PE | PE | MOPC-21 | Mouse IgG1, κ | BioLegend | 400112 |
| CD11b-APC / CD3-APC / CD80-APC | APC | MOPC-21 | Mouse IgG1, κ | BioLegend | 400120 |
| CD15-FITC / PD-L1-FITC / CD8a-FITC | FITC | MOPC-21 | Mouse IgG1, κ | BioLegend | 400110 |
| HLA-DR-Pacific Blue | Pacific Blue | MPC-11 | Mouse IgG2b, κ | BioLegend | 400331 |
| CD4-BV605 | Brilliant Violet 605 | X40 | Mouse IgG1, κ | BD Biosciences | 562652 |
| CD25-BV421 / CD56-BV421 | Brilliant Violet 421 | MOPC-21 | Mouse IgG1, κ | BioLegend | 400158 |
| CD8a-FITC (BD isotype) | FITC | MOPC-21 | Mouse IgG1, κ | BD Biosciences | 555748 |
| CD69-BV711 | Brilliant Violet 711 | MOPC-21 | Mouse IgG1, κ | BioLegend | 400168 |
| CD14-PE/Cy7 | PE/Cyanine7 | MOPC-21 | Mouse IgG1, κ | BioLegend | 400126 |
| CD326(EpCAM) | PE/Cyanine5.5 | MPC-11 | Mouse IgG2b, κ | BioLegend | 400338 |
