## Supplementary figures and images for "A quantitative MDSC infiltration assay in a colorectal cancer organoid-stromal microenvironment for immuno-oncology candidate evaluation"

### Supplementary Figure S1. STRING protein-protein interaction network of secreted factors

#### Slide 1
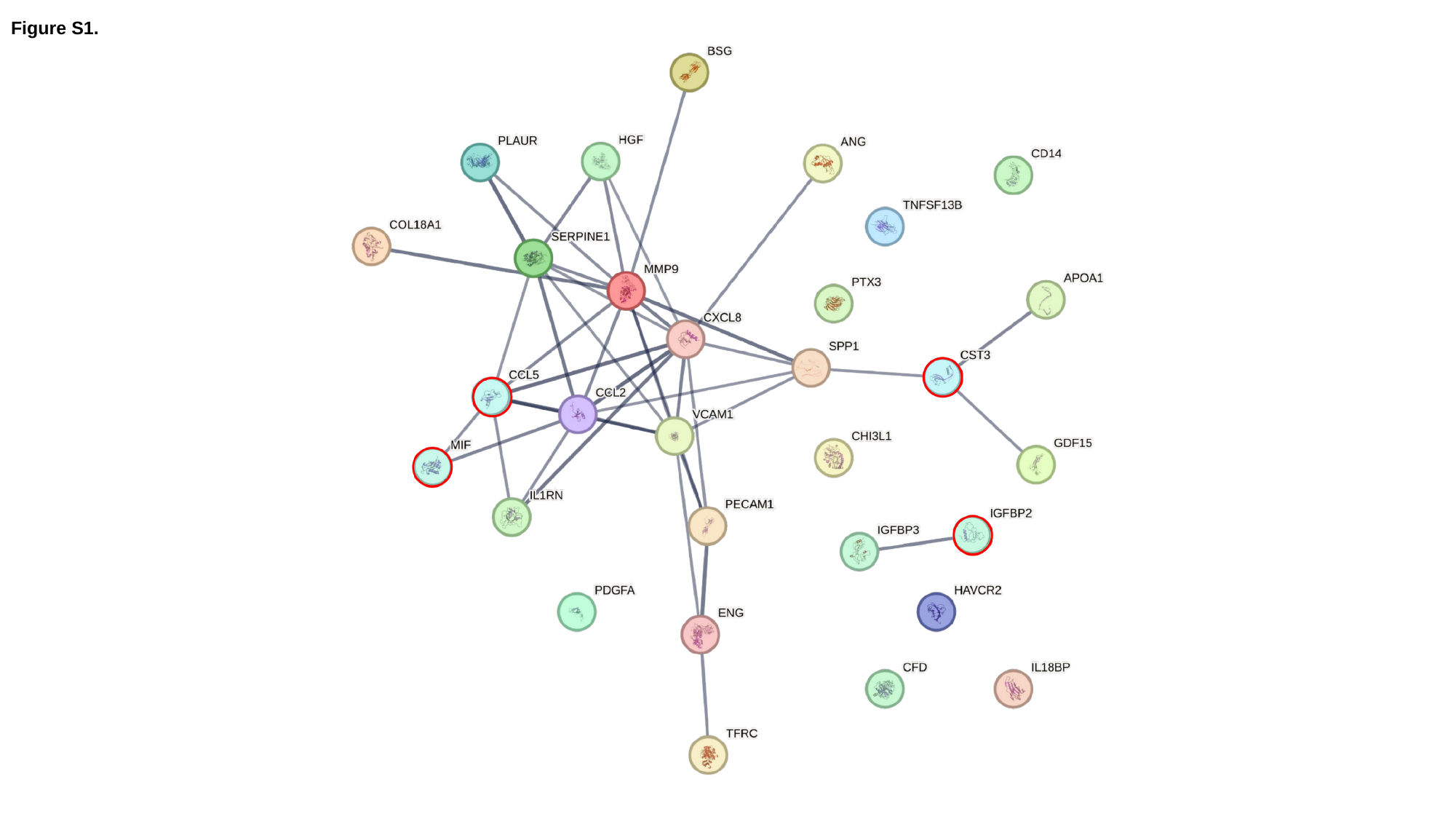

Figure S1.
